# PFOS Exposure Across Pregnancy and Lactation Alters Hepatic Lipid Homeostasis, Drug Processing, and Cellular Stress Responses in hPXR-hCAR-CYP3A4-CYP3A7 Quadruple-Humanized Mouse Dams

**DOI:** 10.64898/2026.12.05.771640

**Authors:** Yufan Zhang, Joe Lim, Julia Yue Cui

**Author notes:** Send correspondence to: Julia Yue Cui, PhD, ATS, DABT Professor and Department Head.

## Abstract

Perfluorooctane sulfonate (PFOS) is a persistent environmental contaminant associated with hepatic metabolic dysfunction, raising public health concerns about its potential contribution to metabolic dysfunction-associated steatotic liver disease (MASLD). Pregnancy and lactation involve extensive maternal metabolic adaptations, yet the effects of sustained PFOS exposure on maternal hepatic homeostasis remain poorly understood. Here, we investigated whether PFOS exposure during pregnancy and lactation disrupts hepatic lipid metabolism, xenobiotic biotransformation, and cellular stress responses using hPXR-CAR-CYP3A4-CYP3A7 quadruple-humanized mice. Female mice received PFOS (0.3 mg/kg body weight) or corn oil vehicle by oral gavage on weekdays, beginning two days before mating and continuing through lactation until weaning (PND21). Maternal hepatic responses were evaluated using histopathology, serum biochemical assays, bulk RNA sequencing (n = 4/group), RT-qPCR, and targeted bile acid profiling by LC–MS/MS. Differentially expressed genes (DEGs) were identified using DESeq2 (FDR-BH < 0.05). PFOS exposure increased hepatocellular cytoplasmic vacuolation and circulating triglycerides without significantly altering serum cholesterol, ALT, or AST. Hepatic transcriptomics identified 706 DEGs (216 upregulated and 490 downregulated). KEGG pathway enrichment revealed significant enrichment of xenobiotic metabolism pathways among upregulated genes, whereas integrin signaling, phosphatidylinositol signaling, focal adhesion, and ABC transporter pathways were enriched among downregulated genes. Consistent with altered lipid homeostasis, PFOS increased hepatic *Fabp1* and *Angptl3* expression while decreasing *Cpt1a*, *Gpam*, and *Ppara*. Xenobiotic-processing genes were differentially regulated, including increased mRNAs of human *CYP3A4*, *Cyp4a14*, and multiple glutathione *S*-transferases, alongside decreased *Ugt1a6b*. Notably, 22 of 23 differentially expressed transporter genes and all six examined nuclear receptor genes were downregulated. Furthermore, PFOS increased *Nqo1* and *Gadd45b* expression while suppressing genes involved in cell proliferation, vascular signaling, and cell adhesion. Despite these extensive transcriptional changes, serum bile acid profiles remained unchanged. Collectively, these findings demonstrated that maternal PFOS exposure induces steatosis-like hepatic alterations and extensive transcriptional remodeling of lipid metabolism, xenobiotic-processing, and cellular regulatory pathways, highlighting potential maternal hepatic vulnerability to environmental toxicants during pregnancy and lactation.

## INTRODUCTION

Liver plays a central role in systemic metabolic homeostasis and xenobiotic biotransformation, coordinating nutrient metabolism, lipid synthesis and oxidation, and the detoxification and elimination of endogenous and exogenous compounds. Disruption of these functions contributes to metabolic dysfunction-associated steatotic liver disease (MASLD), which is an increasingly prevalent chronic liver disorder. Epidemiological studies estimated that nonalcoholic fatty liver disease (NAFLD), the predecessor classification of MASLD, affects approximately 30-32% of adults worldwide (Riazi et al., 2022; Younossi et al., 2023), while the age-adjusted prevalence of MASLD among U.S. adults is approximately 31.9% (Kim et al., 2025). Clinically, MASLD is characterized by hepatic steatosis in the presence of cardiometabolic risk factors and encompasses a disease spectrum that may progress from isolated steatosis to metabolic dysfunction-associated steatohepatitis (MASH), fibrosis, cirrhosis, and hepatocellular carcinoma (Rinella et al., 2023; European Association for the Study of the et al., 2024). The pathogenesis of MASLD is multifactorial, involving interactions among genetic susceptibility, metabolic dysfunction, dietary factors, and environmental exposures. Western dietary patterns, characterized by high consumption of saturated fats, refined carbohydrates, and processed foods, are associated with increased MASLD risk (Hassani Zadeh et al., 2021). Emerging epidemiological and experimental evidence further implicates environmental pollutants, including per- and polyfluoroalkyl substances (PFAS), as potential contributors to hepatic steatosis and metabolic dysfunction (Rajak et al., 2022; Zhang et al., 2023; Li et al., 2025).

Among the diverse group of PFAS, perfluorooctane sulfonate (PFOS) is a highly persistent and bioaccumulative environmental contaminant historically used in aqueous film-forming firefighting foams, surface treatments, and various industrial and consumer applications. Despite restrictions on its production and use, PFOS remains widely distributed in the environment, with human exposure occurring through contaminated drinking water, food, particularly fish and seafood, indoor dust, and occupational sources (Chain et al., 2018; Sunderland et al., 2019). Its prolonged biological persistence, with an estimated human serum elimination half-life of approximately 3-6 years, raises concerns about chronic exposure and associated adverse health effects (Rosato et al., 2024). The liver is a major target of PFOS toxicity. A systematic review and meta-analysis reported a positive association between PFOS exposure and circulating alanine aminotransferase (ALT), a biomarker of hepatocellular injury (Costello et al., 2022). Emerging human studies have further investigated the associations between PFOS exposure and hepatic steatosis, fibrosis, and MASLD, although findings remain inconsistent across populations and study designs (Zhang et al., 2023; Samala et al., 2024; Flam et al., 2025). Experimental studies provide additional evidence that PFOS can perturb hepatic lipid metabolism. In mouse models, PFOS exposure has been reported to increase hepatic lipid accumulation and exacerbate high-fat diet-associated steatosis (Marques et al., 2020; Ling et al., 2023). Conversely, other experimental studies have reported attenuation of diet-induced hepatic steatosis following PFOS exposure, suggesting that its metabolic effects may depend on dietary conditions and experimental context (Ling et al., 2023). Collectively, these findings implicate PFOS as a potential environmental modifier of hepatic metabolic homeostasis and highlight the need to investigate its effects under physiologically vulnerable conditions.

Pregnancy and lactation are characterized by extensive metabolic adaptations that alter maternal hepatic lipid metabolism, glucose homeostasis, and nutrient utilization to support fetal development and milk production (Ghio et al., 2011; Fang et al., 2024; Yang et al., 2025). Pregnancy-associated insulin resistance and changes in lipid metabolism may increase susceptibility to hepatic metabolic dysfunction, particularly in women with preexisting cardiometabolic risk factors. Indeed, maternal MASLD has been associated with increased risks of gestational diabetes, hypertensive complications, and preterm birth (Sarkar et al., 2020; El Jamaly et al., 2022). Emerging evidence suggests that PFOS exposure during pregnancy can alter maternal hepatic lipid metabolism (Ho et al., 2023), highlighting the need to investigate its metabolic and toxicological consequences throughout pregnancy and lactation.

Pregnane X receptor (PXR) and constitutive androstane receptor (CAR) are key nuclear receptors regulating hepatic drug-metabolizing enzymes and transporters (together called “drug-processing genes”), with additional roles in lipid and energy metabolism. Previous *in vitro* luciferase reporter assays demonstrated that PFOS does not directly activate human PXR or CAR but instead activate the lipid-sensing nuclear receptor proliferator-activated receptor alpha (PPARα) (Behr et al., 2020b). However, *in vivo* evidence suggests that PFOS can modulate PXR- and CAR-responsive pathways; notably, PFOS exposure increased hepatic expression of cytochrome P450 3a11 (*Cyp3a11)* (the prototypical PXR-target gene) and *Cyp2b10* (the prototypical CAR-target gene) in wild-type, PPARα-null, and PPARα-humanized mice, indicating that PXR and CAR signaling are important in PFOS mediated gene regulation (Su et al., 2022). Importantly, species-specific differences in PXR/CAR ligand recognition and CYP3A regulation underscore the need for humanized animal models to investigate xenobiotic responses *in vivo* (Gonzalez and Yu, 2006; Cheng et al., 2011; Wang et al., 2012). The CYP3A subfamily plays a major role in the metabolism of clinically used drugs, with CYP3A4 being the predominant drug-metabolizing CYP enzyme in the adult human liver and CYP3A7 being the major fetal CYP3A isoform (Li and Lampe, 2019; Klyushova et al., 2022). Therefore, in the present study, we utilized the hPXR-hCAR-CYP3A4-CYP3A7 quadruple-humanized transgenic mouse model as we described before (Liem et al., 2026).

In summary, despite growing evidence linking PFOS exposure to hepatic metabolic dysfunction, a critical knowledge gap remains regarding its effects on maternal liver function during pregnancy and lactation. In the present study, we hypothesized that sustained maternal PFOS exposure disrupts hepatic xenobiotic biotransformation and lipid homeostasis. To test this hypothesis, we utilized hPXR-hCAR-CYP3A4-CYP3A7 quadruple-humanized transgenic mice to investigate PFOS-induced alterations in maternal hepatic gene expression, lipid metabolism, and cellular stress responses following exposure throughout pregnancy and lactation.

## MATERIALS AND METHODS

### Animals and PFOS exposure

Two- to three-month-old female hPXR-hCAR-CYP3A4-CYP3A7 quadruple-humanized transgenic mice were maintained under specific pathogen-free (SPF) conditions in individually ventilated cages at 21-25°C and 40-60% relative humidity, with a 12-h light/12-h dark cycle. Following one week of acclimatization, female mice were randomly assigned to vehicle control or PFOS treatment groups. Perfluorooctane sulfonate (PFOS; CAS No. 2795-39-3; AccuStandard, New Haven, CT, USA) was dissolved in corn oil (Sigma-Aldrich, St. Louis, MO, USA). Mice were administered either corn oil (vehicle control; 10 ml/kg body weight) or PFOS (0.3 mg/kg body weight) by oral gavage once daily on weekdays, beginning two days before mating and continuing throughout gestation and lactation until offspring weaning at postnatal day 21 (PND21; **Figure 1**).

**Figure 1.**
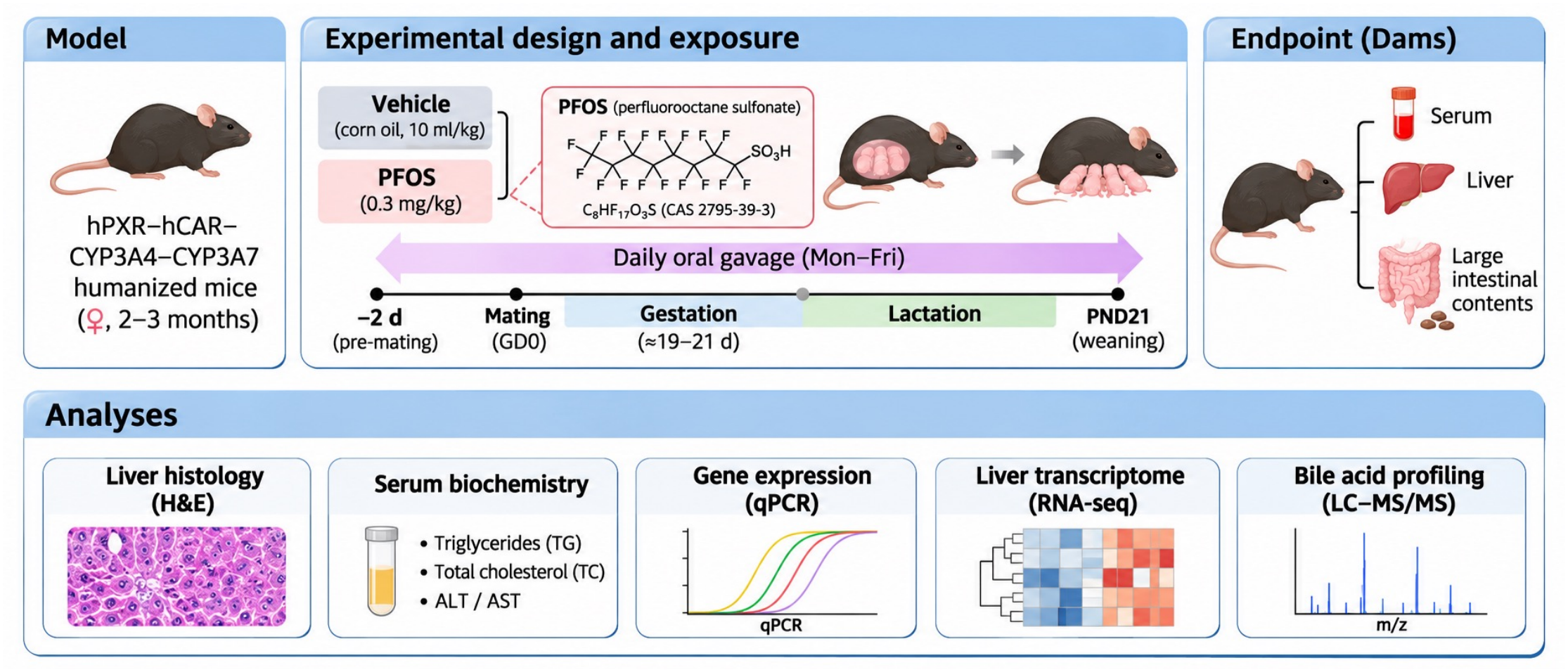
Experimental design of maternal PFOS exposure in hPXR-hCAR-CYP3A4-CYP3A7 quadruple humanized transgenic mice. Two- to three-month-old female hPXR-hCAR-CYP3A4-CYP3A7 quadruple-humanized transgenic mice were randomly assigned to vehicle control or PFOS treatment groups following one week of acclimatization. Mice received corn oil (vehicle, 10 ml/kg) or PFOS (0.3 mg/kg body weight) by oral gavage once daily on weekdays, beginning two days before mating and continuing throughout gestation and lactation until offspring weaning at postnatal day 21 (PND21). At the study endpoint, dams were euthanized, and serum, liver tissues, and large intestinal contents were collected. Maternal hepatic responses were assessed by histopathological examination (H&E staining), serum biochemical assays, quantitative real-time PCR (RT-qPCR), RNA sequencing (RNA-seq), and serum bile acid profiling using liquid chromatography–tandem mass spectrometry (LC–MS/MS).

At the study endpoint, dams were euthanized by CO₂ inhalation, followed by thoracotomy and cardiac puncture for blood collection. Liver and other relevant tissues were collected, snap-frozen in liquid nitrogen, and stored at -80°C until further analysis. Large intestinal contents were flushed with 10 mL sterile phosphate-buffered saline (PBS; Gibco, Thermo Fisher Scientific, Waltham, MA, USA), centrifuged to collect the solid fraction, snap-frozen in liquid nitrogen, and stored at −80°C. All animal procedures were approved by the Institutional Animal Care and Use Committee (IACUC) at the University of Washington and conducted in accordance with institutional animal care guidelines.

### Liver histopathology

Fresh liver tissues were fixed in 4% neutral-buffered formalin (Cat. No. SF100-4; Thermo Fisher Scientific, Waltham, MA, USA) for 24 h at room temperature. Fixed tissues were subsequently transferred to 70% ethanol and stored at 4°C until processing. Liver samples were embedded in paraffin, sectioned at 5 μm thickness, and stained with hematoxylin and eosin (H&E) for histopathological evaluation.

### Serum biochemical analyses

Serum triglyceride (TG) and total cholesterol (TC) concentrations were quantified using commercially available assay kits (Abcam, Cambridge, MA, USA) according to the manufacturer’s instructions. Serum alanine aminotransferase (ALT) and aspartate aminotransferase (AST) activities were determined using colorimetric assay kits (Sigma-Aldrich, St. Louis, MO, USA). All measurements were corrected using appropriate blank and standard wells.

### Quantitative real-time PCR

Total RNA was isolated from frozen liver tissues using RNA-Bee reagent (Tel-Test Inc., Friendswood, TX, USA) according to the manufacturer’s instructions. RNA concentrations were determined using a NanoDrop 1000 spectrophotometer (Thermo Scientific, Waltham, MA, USA). Complementary DNA (cDNA) was synthesized using the High-Capacity cDNA Reverse Transcription Kit (Life Technologies, CA, USA).

Quantitative real-time PCR (RT-qPCR) was performed using SsoAdvanced Universal SYBR Green Supermix on a CFX384 Real-Time PCR Detection System (Bio-Rad Laboratories, Hercules, CA, USA). Relative mRNA expression was calculated using the comparative threshold cycle (ΔΔCq) method, with *Gapdh* as the reference gene. Primer sequences are in **Supplementary Table 1**.

### 5. Liver RNA sequencing and primary data analysis

Liver transcriptomic profiling was performed using samples from four randomly selected dams per treatment group (n = 4/group). Total RNA integrity was initially evaluated by formaldehyde–agarose gel electrophoresis through visualization of the 28S and 18S ribosomal RNA bands and further assessed using an Agilent 2100 Bioanalyzer. RNA sequencing was performed by Novogene (Sacramento, CA, USA). Paired-end (2×150bp) bulk RNA-sequencing reads were aligned to the mouse reference genome (GRCm39) and human reference genome (hg38) using HISAT2. Sequence alignment files were converted from SAM to BAM format using SAMtools (v1.8). Gene-level read counts were quantified using featureCounts from the Rsubread package (v2.22.1), with GENCODE mouse annotation (vM35) and human hg38 gene annotations.

### Serum Bile Acid Extraction and LC-MS/MS Quantification

Serum bile acids were extracted under refrigerated conditions (4°C). Briefly, 50 μL serum was mixed with 10 μL internal standard (IS) solution in a 2-mL microcentrifuge tube and vortexed for 5–10 min. Subsequently, 500 μL ice-cold HPLC-grade methanol was added, followed by vortex mixing and centrifugation at 21,000 × *g* for 10 min at 4°C. The supernatant was transferred to a fresh tube, and the remaining pellet was re-extracted with an additional 500 μL methanol under identical conditions. The combined supernatants were vacuum-dried at low temperature for approximately 2.5 h and reconstituted in 100 μL of 50% methanol. Samples were centrifuged at 20,000 × *g* for 10 min, and 50 μL supernatant was transferred to an autosampler vial for analysis.

Bile acid quantification was performed using previously established LC–MS/MS methods (Zhang and Klaassen, 2010). Nineteen bile acid standards were prepared in 50% methanol–water, with calibration concentrations ranging from 0.05 to 10,000 ng/mL. Five deuterated internal standards (d4-CA, d4-CDCA, d4-DCA, d4-LCA, and d4-GCDCA) were combined at a final concentration of 10 μM.

Chromatographic separation was performed using an Agilent 1290 UPLC system coupled to an Agilent 6495 triple quadrupole mass spectrometer equipped with an electrospray ionization source. Separation was achieved using a ZORBAX Eclipse Plus C18 column (2.1 × 100 mm, 1.8 μm; Agilent Technologies, Santa Clara, CA, USA). Mobile phases A and B consisted of 10 mM ammonium acetate in acetonitrile–water mixtures (20:80 and 80:20, v/v, respectively). The injection volume was 5 μL, with a flow rate of 0.4 mL/min, column temperature of 45°C, and autosampler temperature of 9°C. The gradient elution program (A:B, v/v) was 95:5 at 0-5 min, 75:25 at 5–17.5 min, 50:50 at 17.5-22 min, 20:80 at 22-24.5 min, and 95:5 at 24.5-28 min. Mass spectra were acquired in negative-ion electrospray mode using multiple reaction monitoring (MRM).

### Statistical Analysis

Statistical analyses of RT-qPCR, serum biochemical measurements, and bile acid concentrations were performed using GraphPad Prism (GraphPad Software, La Jolla, CA, USA). Comparisons between vehicle and PFOS groups were conducted using two-tailed Student’s *t*-tests, with statistical significance defined as *p* < 0.05. For RNA-Seq, differential gene expression analysis between PFOS-exposed and vehicle-treated dams was performed using DESeq2 in R. Differentially expressed genes (DEGs) were identified using a false discovery rate (FDR)-adjusted *p*-value threshold of 0.05. Gene Ontology (GO) enrichment analysis was conducted using the TopGO package (v2.59.0) in R. For exploratory analyses and visualization, RNA-seq data were normalized using transcripts per million (TPM) and DESeq2 size-factor normalization approaches. Principal component analysis (PCA) was performed on TPM values after filtering genes with expression variability below the first quartile of standard deviation. Gene expression heatmaps were generated using pheatmap (v1.0.12) and ggplot2 (v3.5.2). Expression values were log2-transformed and standardized by gene using z-score normalization before visualization. Data are presented as mean ± standard error of the mean (SEM), unless otherwise indicated. Statistical significance relative to vehicle controls is indicated by *p* < 0.05.

## RESULTS

### PFOS exposure induced widespread hepatic transcriptomic alterations and differentially enriched metabolic and cellular signaling pathways

To characterize the effects of PFOS exposure across pregnancy and lactation on the maternal hepatic transcriptome, we performed RNA sequencing of liver tissues collected from hPXR-hCAR-CYP3A4-CYP3A7 quadruple-humanized mouse dams at weaning (PND21). Compared with vehicle controls, PFOS exposure significantly altered the expression of 706 genes, including 216 upregulated and 490 downregulated genes (FDR-BH < 0.05; **Figure 2A**), indicating a predominance of transcriptional downregulation. To investigate the biological processes associated with these transcriptional alterations, Kyoto Encyclopedia of Genes and Genomes (KEGG) pathway enrichment analysis was performed separately for upregulated and downregulated differentially expressed genes (DEGs, FDR-BH<0.05, |log2 fold change| > 1). Among upregulated genes, the most significantly enriched pathways included glutathione metabolism (adjusted *p* = 9.35 × 10^⁻^□), fluid shear stress and atherosclerosis (adjusted *p* = 1.06 × 10^⁻^³), drug metabolism–cytochrome P450 (adjusted *p* = 1.47 × 10^⁻^³), and metabolism of xenobiotics by cytochrome P450 (adjusted *p* = 1.94 × 10^⁻^³; **Figure 2B**). Additional enriched pathways included chemical carcinogenesis-DNA adducts, hepatocellular carcinoma, drug metabolism–other enzymes, chemical carcinogenesis-receptor activation, pathways in cancer, and chemical carcinogenesis–reactive oxygen species. Collectively, these enrichment patterns highlighted PFOS-associated transcriptional changes in xenobiotic biotransformation, glutathione-related metabolism, and cellular responses to chemical exposure. In contrast, downregulated DEGs were significantly enriched in pathways associated with cell signaling, extracellular matrix interactions, and cellular structural organization (**Figure 2C**). The most significantly enriched pathway was integrin signaling (adjusted *p* = 4.24 × 10^⁻^□), followed by the phosphatidylinositol signaling system (adjusted *p* = 1.67 × 10^⁻^□), proteoglycans in cancer (adjusted *p* = 2.46 × 10^⁻^□), and focal adhesion (adjusted *p* = 2.63 × 10^⁻^□). Other enriched pathways included ABC transporters (adjusted *p* = 5.23 × 10^⁻^□), adherens junction (adjusted *p* = 1.02 × 10^⁻^³), Rap1 signaling, cellular senescence, microRNAs in cancer, and prolactin signaling. These findings suggested that PFOS exposure was associated with coordinated downregulation of genes involved in cell-matrix interactions, intracellular signaling, membrane transport, and cellular growth regulation.

**Figure 2.**
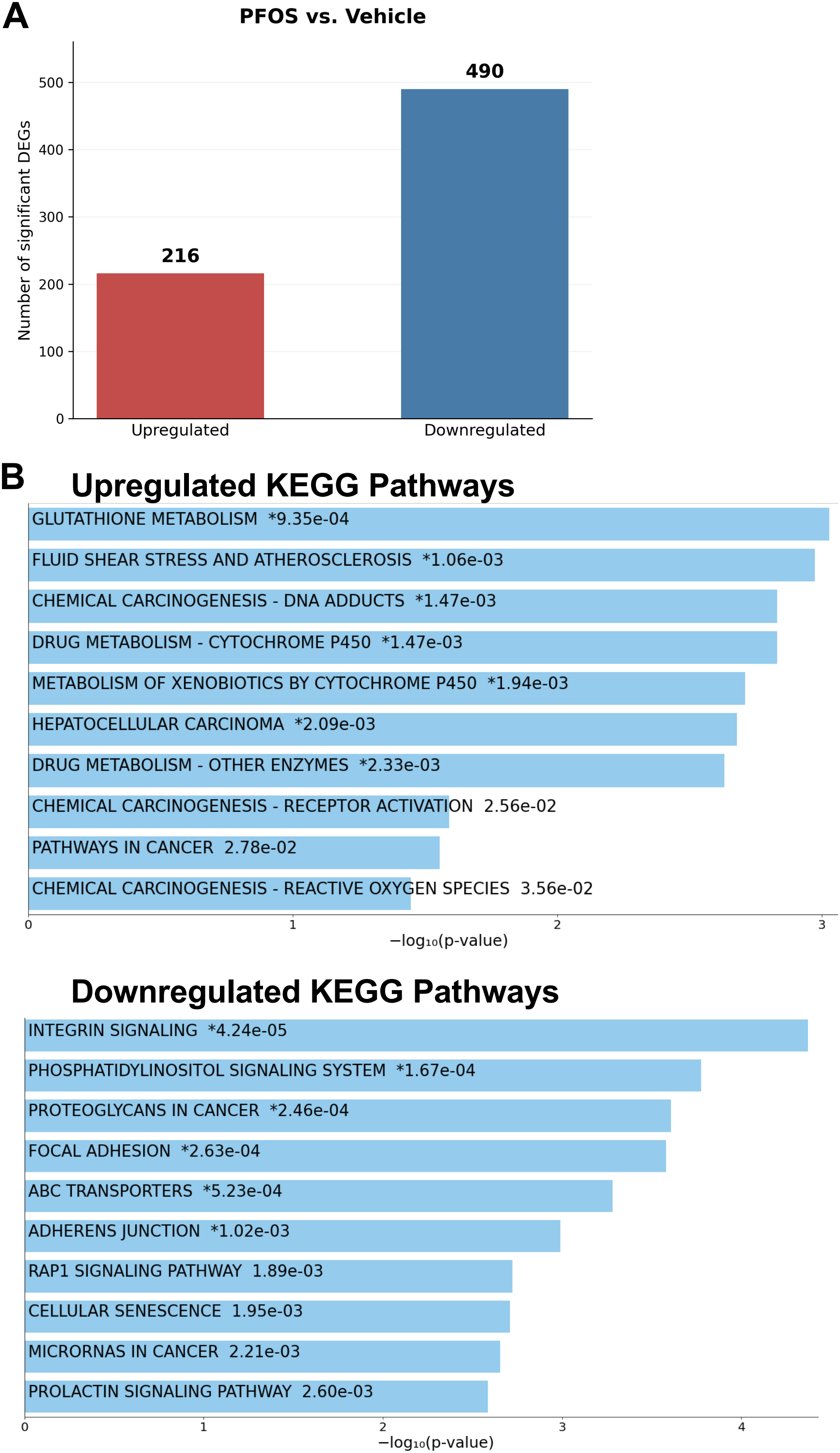
Maternal PFOS exposure induced widespread hepatic transcriptional changes and alters metabolic and cellular signaling pathways. **A.** Numbers of significantly upregulated and downregulated hepatic genes in PFOS-exposed dams compared with vehicle controls, identified by RNA-seq differential expression analysis using DESeq2. A total of 706 significantly differentially expressed genes (DEGs) were identified, including 216 upregulated and 490 downregulated genes (FDR-BH < 0.05). **B.** Kyoto Encyclopedia of Genes and Genomes (KEGG) pathway enrichment analysis of upregulated and downregulated DEGs (Enrichr, |log2FoldChange| > 1 and FDR-BH < 0.05). Upregulated genes were enriched in pathways related to glutathione metabolism, chemical carcinogenesis, cytochrome P450-mediated drug metabolism, and xenobiotic metabolism. Downregulated genes were enriched in pathways associated with integrin signaling, phosphatidylinositol signaling, proteoglycans, focal adhesion, actin cytoskeleton organization, and cellular junctions. Bars represent enrichment significance expressed as −log10(p-value); asterisks (*) represent statistically significant pathways after multiple testing correction (adjusted *p* < 0.05).

In summary, these results demonstrated that PFOS exposure across pregnancy and lactation induced extensive remodeling of the maternal hepatic transcriptome, characterized by enrichment of xenobiotic- and glutathione metabolism-related pathways among upregulated genes and cell adhesion, signaling, and transporter-related pathways among downregulated genes.

### Maternal PFOS exposure induced hepatic steatosis-like histopathological changes and altered lipid and glucose metabolism

To investigate whether PFOS exposure across pregnancy and lactation affects maternal hepatic lipid homeostasis, we examined liver histopathology, serum biochemical markers, and hepatic expression of genes involved in lipid and glucose metabolism. H&E staining revealed increased hepatocellular cytoplasmic vacuolation in PFOS-exposed dams compared with vehicle controls, consistent with steatosis-like histopathological changes (**Figure 3A**). Despite these histological alterations, serum ALT and AST activities were not significantly different between groups (**Figure 3B**). Serum triglyceride concentrations were significantly elevated following PFOS exposure, whereas total cholesterol concentrations remained unchanged (**Figure 3C**).

**Figure 3.**
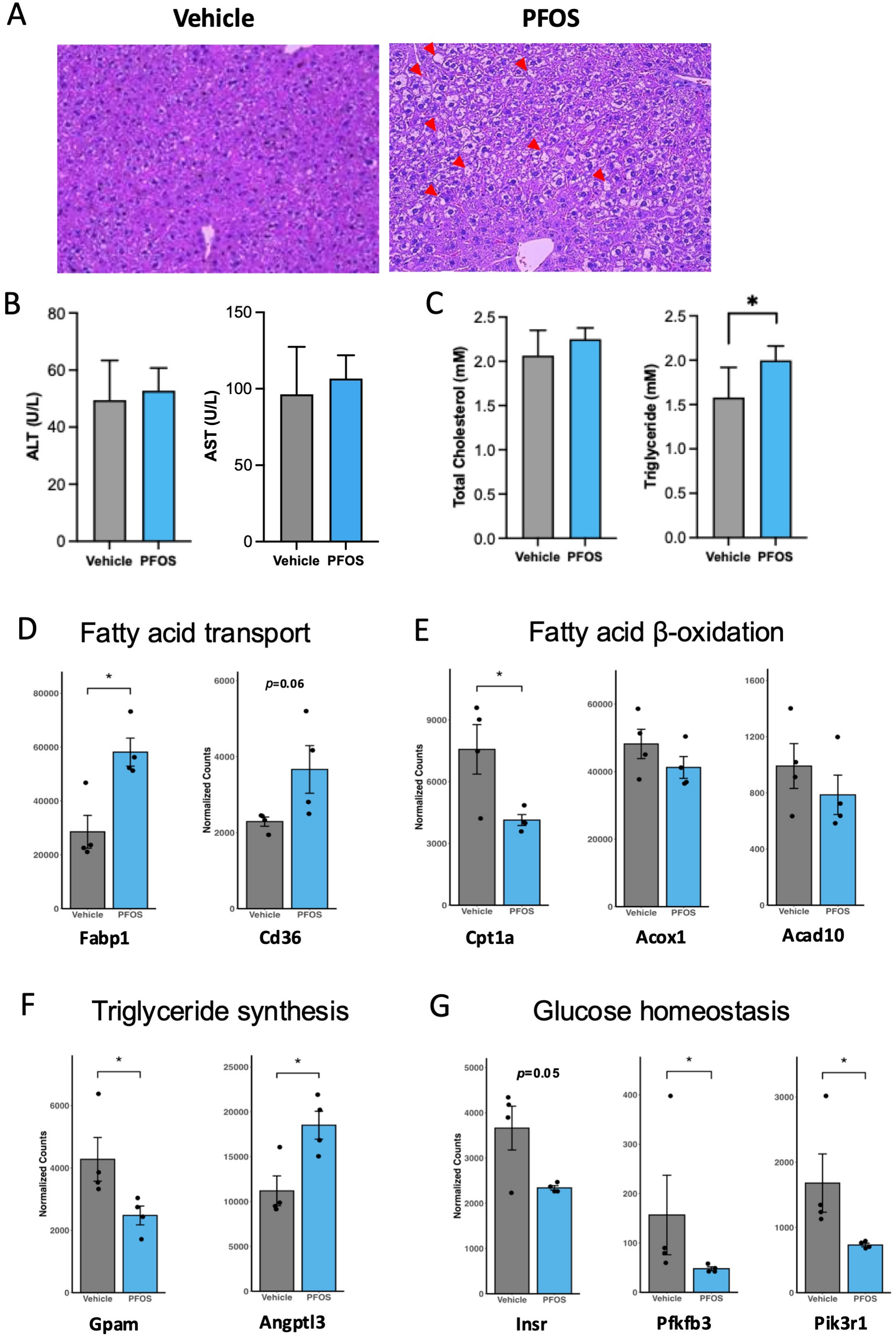
Maternal PFOS exposure increases serum triglyceride levels and induces steatosis-like hepatocellular vacuolation. **A.** Representative hematoxylin and eosin (H&E)-stained liver sections demonstrated increased hepatocellular cytoplasmic vacuolation (red arrows) in PFOS-exposed dams, consistent with steatosis-like histopathological changes. **B-C.** Serum biochemical measurements (**B:** ALT and AST; **C:** total cholesterol and triglyceride) in serum following vehicle or PFOS exposure throughout pregnancy and lactation. Serum triglyceride (TG) concentrations were significantly increased in PFOS-exposed dams. **D.** mRNA expression of genes involved in fatty acid transport (Fabp1 and Cd36) in livers of vehicle or PFOS-exposed dams. **E.** mRNA expression of genes involved in fatty acid β-oxidation (Cpt1a, Acox1, Acad10) in livers of vehicle or PFOS-exposed dams. **F.** mRNA expression of genes involved in triglyceride synthesis (Gpam and Angptl3) in livers of vehicle or PFOS-exposed dams. **G.** mRNA expression of genes involved in glucose homeostasis (Insr, Pfkfb3 and Pik3r1) in livers of vehicle or PFOS-exposed dams. Asterisks: C: student’s t-test (p < 0.05); D-G: DESeq2, FDR-BH < 0.05.

To further characterize the transcriptional changes associated with altered hepatic lipid homeostasis, we examined genes involved in fatty acid transport, fatty acid β-oxidation, and triglyceride metabolism. PFOS exposure significantly increased hepatic expression of *Fabp1* (fatty acid-binding protein 1), which is involved in intracellular fatty acid trafficking, whereas *Cd36* (cluster of differentiation 36), a fatty acid uptake transporter, exhibited an increasing trend that did not reach statistical significance (*p* = 0.06; **Figure 3D**). In contrast, *Cpt1a* (carnitine palmitoyltransferase 1A), encoding a key enzyme involved in mitochondrial long-chain fatty acid β-oxidation, was significantly downregulated following PFOS exposure. The expression of two additional fatty acid oxidation-related genes, *Acox1* (acyl-CoA oxidase 1) and *Acad10* (acyl-CoA dehydrogenase family member 10), showed decreasing trends without reaching statistical significance (**Figure 3E**).

PFOS exposure also altered the expression of genes associated with hepatic triglyceride metabolism. Specifically, *Gpam*, which encodes glycerol-3-phosphate acyltransferase, was significantly downregulated, whereas *Angptl3* (angiopoietin-like protein 3) was significantly upregulated (**Figure 3F**). To note, ANGPTL3 is involved in the regulation of circulating triglyceride metabolism through inhibition of lipoprotein lipase activity, suggesting that increased hepatic *Angptl3* expression may be associated with the elevated serum triglyceride concentrations observed in PFOS-exposed dams.

We next investigated hepatic genes involved in glucose metabolism and insulin signaling. *Insr* (insulin receptor) exhibited a decreasing trend following PFOS exposure (*p* = 0.05), whereas *Pfkfb3* (6-phosphofructo-2-kinase/fructose-2,6-bisphosphatase 3) and *Pik3r1* (phosphoinositide-3-kinase regulatory subunit 1), which are involved in glycolytic regulation and insulin-mediated signaling, respectively, were significantly downregulated (**Figure 3G**). These findings suggest that maternal PFOS exposure alters the hepatic transcriptional regulation of glucose metabolism and insulin signaling, potentially affecting glucose homeostasis and insulin responsiveness. Collectively, these findings demonstrate that PFOS exposure across pregnancy and lactation was associated with steatosis-like hepatic histopathological alterations, elevated circulating triglycerides, and coordinated changes in mRNAs of genes involved in fatty acid transport, β-oxidation, triglyceride metabolism, and glucose homeostasis in hPXR-hCAR-CYP3A4-CYP3A7 quadruple-humanized mouse dams.

### Maternal PFOS Exposure did not significantly alter bile acid homeostasis

Serum concentrations of primary, secondary, and conjugated bile acids were not significantly altered by maternal PFOS exposure (**Supplementary Figure 1A**). Similarly, hepatic expression of genes involved in bile acid synthesis, including *Cyp7a1* (cholesterol 7α-hydroxylase), *Cyp27a1* (sterol 27-hydroxylase), *Cyp8b1* (sterol 12α-hydroxylase), and *Sult2a1* (sulfotransferase family 2A member 1), remained unchanged (**Supplementary Figure 1B**). No significant changes were observed in the expression of bile acid regulatory factors, including *Fxr* (farnesoid X receptor), *Shp* (small heterodimer partner), *Rxra* (retinoid X receptor alpha), and *Hnf4a* (hepatocyte nuclear factor 4 alpha). However, *Hnf4aos* (hepatocyte nuclear factor 4 alpha, opposite strand), a long noncoding RNA, was significantly upregulated (**Supplementary Figure 1C**). Furthermore, genes encoding bile acid uptake transporters, including *Slc10a1* (solute carrier family 10 member 1), *Slco1b2* (solute carrier organic anion transporter family member 1B2), *Slco1a1* (solute carrier organic anion transporter family member 1A1), and *Slc10a2* (solute carrier family 10 member 2), as well as efflux transporters *Abcb11* (ATP-binding cassette subfamily B member 11) and *Abcc2* (ATP-binding cassette subfamily C member 2), were not significantly altered (**Supplementary Figure 2**). Collectively, these findings indicate that maternal PFOS exposure did not significantly affect the measured serum bile acid profiles or most hepatic bile acid homeostasis-related genes.

### Maternal PFOS exposure differentially regulated hepatic drug-processing genes, Including phase I and phase II enzymes, transporters, and nuclear receptors (NRs)

To further characterize the effects of PFOS exposure across pregnancy and lactation on hepatic xenobiotic metabolism, we examined the expression of genes encoding phase I and phase II drug-metabolizing enzymes, membrane transporters, and NRs. Two-way hierarchical clustering of normalized RNA-seq expression profiles revealed distinct transcriptional patterns between vehicle- and PFOS-exposed dams, with coordinated changes across multiple classes of hepatic drug-processing genes (**Figure 4**). All genes included in the heatmap were significantly differentially expressed (FDR-BH < 0.05). In general, phase I and phase II metabolism-related genes exhibited heterogeneous transcriptional responses, although there were more up-reguulated genes following PFOS exposure. In contrast, transporter genes displayed a predominantly downregulated pattern, while all six nuclear receptor genes were consistently downregulated. These findings highlight distinct, coordinated transcriptional responses across hepatic drug-processing gene families following maternal PFOS exposure.

**Figure 4.**
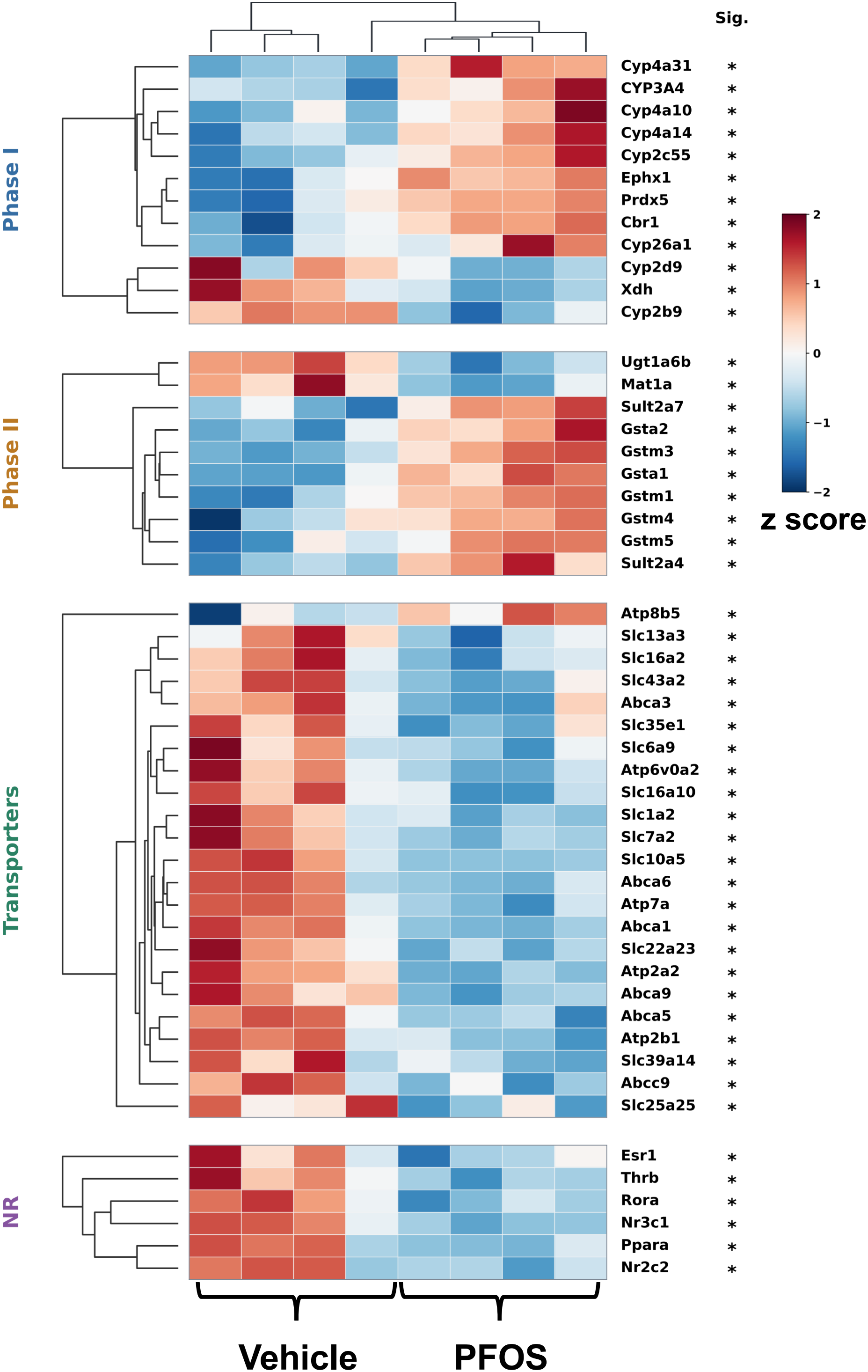
Maternal PFOS exposure differentially regulates hepatic Phase I and Phase II enzymes, transporters, and nuclear receptors. Two-way hierarchical clustering dendrogram showing the relative expression patterns (z-scores) of 51 significantly differentially expressed genes associated with hepatic xenobiotic biotransformation and metabolic regulation in vehicle- and PFOS-exposed dams. Genes were categorized into phase-I enzymes (12 genes), phase-II enzymes and related metabolic proteins (10 genes), membrane transporters (23 genes), and nuclear receptors (6 genes). Hierarchical clustering was performed using Euclidean distance and average linkage. Red and blue indicate relatively higher and lower expression, respectively. PFOS exposure was associated with increased expression of selected phase-I and phase-II enzymes, widespread downregulation of membrane transporters, and reduced expression of several nuclear receptors. Asterisks indicate significantly differentially expressed genes (FDR-BH < 0.05).

#### Phase-I enzymes

To further characterize the differential expression patterns of Phase I drug-metabolizing genes identified in the heatmap, we examined individual gene expression changes and validated selected findings by RT-qPCR. RNA-seq analysis revealed significant upregulation of several Cyp genes, including *Cyp2c55*, human *CYP3A4* (indicating human PXR activation), the PPARα target genes *Cyp4a10*, *Cyp4a14*, and *Cyp4a31*, as well as the retinoic acid metabolizing enzyme *Cyp26a1* (**Figure 5A**). Additionally, *Ephx1* (epoxide hydrolase 1) and *Prdx5* (peroxiredoxin 5) were significantly upregulated. In contrast, *Cyp2b9*, *Cyp2d9*, and *Xdh* (xanthine dehydrogenase) were significantly downregulated, indicating selective transcriptional regulation of Phase I metabolism-related genes following maternal PFOS exposure. Consistent with the RNA-seq results, RT-qPCR showed that the mRNAs of human *CYP3A4* and *Cyp4a14* were significantly upregulated in PFOS-exposed dams, whereas *Cyp1a2* (prototypical aryl hydrocarbon receptor target gene) and *Cyp2b10* (prototypical CAR target gene) showed no significant differences between treatment groups. Furthermore, *Nqo1* (NAD(P)H quinone dehydrogenase 1), which encodes an oxidoreductase involved in cellular defense against electrophilic and oxidative stress and the prototypical target gene of NRF2 (Nuclear factor erythroid 2–related factor 2), was significantly upregulated by RT-qPCR. These findings indicate that PFOS during pregnancy and lactation activated hPXR, PPARα, and Nrf2 pathways but did not significantly impact or AhR or CAR pathways in liver.

**Figure 5.**
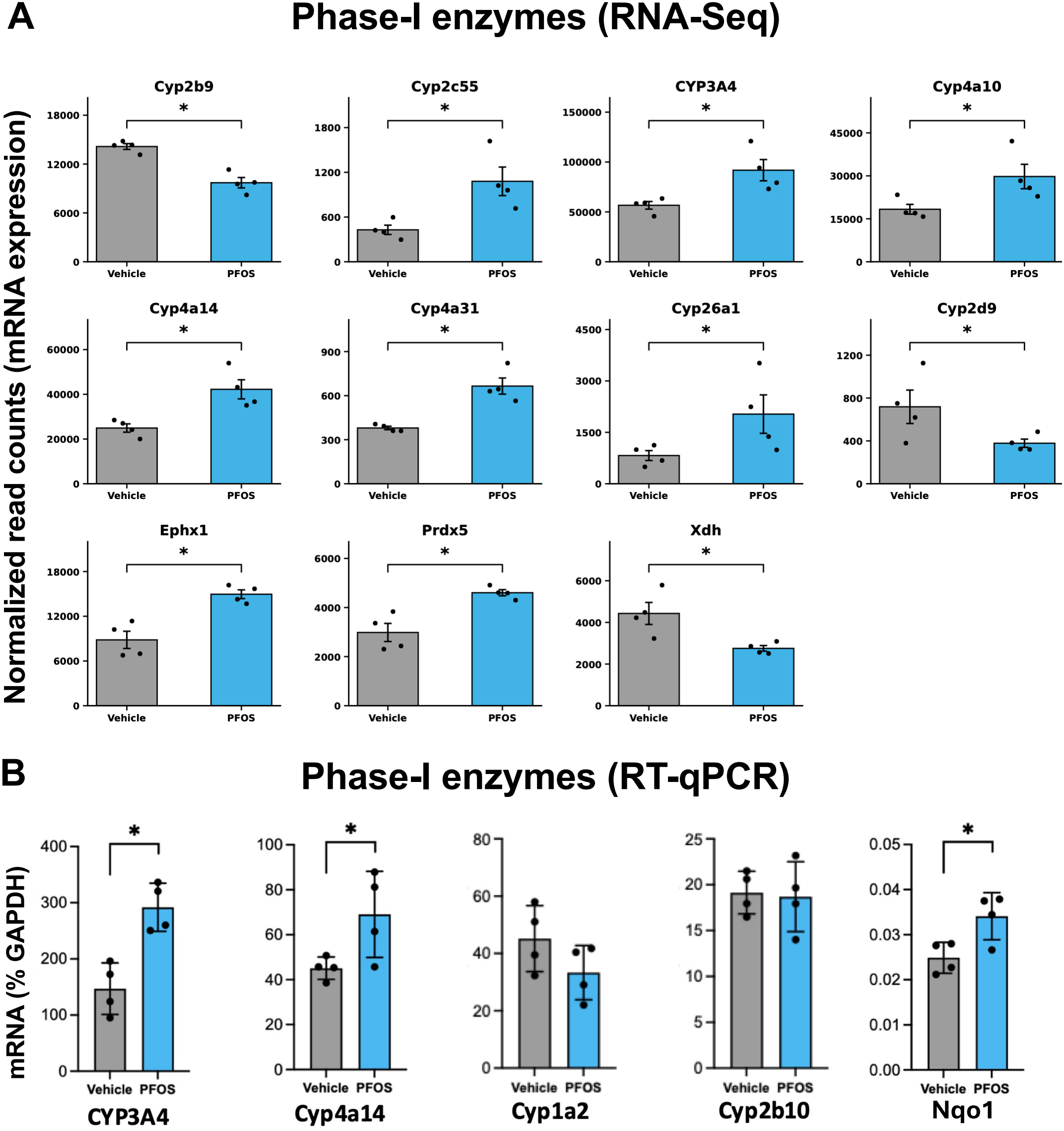
Maternal PFOS exposure altered the hepatic mRNA expression of phase-I drug-metabolizing enzymes. **A.** RNA-seq analysis of hepatic phase I enzyme-associated genes in vehicle- and PFOS-exposed dams. PFOS exposure significantly increased the expression of Cyp2c55, human CYP3A4, Cyp4a10, Cyp4a14, Cyp4a31, Cyp26a1, Ephx1, and Prdx5, while decreasing Cyp2b9, Cyp2d9, Xdh, and Cbr1. **B.** RT-qPCR analysis of selected phase I xenobiotic-metabolizing genes to evaluate transcriptional responses to PFOS exposure. Gene expression was normalized to Gapdh. For RNA-seq, bars represent mean ± SEM of normalized counts from four biological replicates per group, with individual data points displayed. Asterisks indicate FDR-BH < 0.05 for the RNA-seq comparisons (DESeq2). RT-qPCR statistical significance was determined using two-tailed Student’s t-tests, with *p* < 0.05 considered significant.

#### Phase-II enzymes

We further examined the transcriptional responses of Phase II drug-metabolizing and associated metabolic genes to maternal PFOS exposure (**Figure 6**). RNA-seq analysis revealed significant upregulation of multiple glutathione *S*-transferase (Gst) genes, including *Gsta1* (glutathione S-transferase alpha 1), *Gstm1* (glutathione S-transferase mu 1), *Gstm3* (glutathione S-transferase mu 3), *Gstm4* (glutathione S-transferase mu 4), and *Gstm5* (glutathione S-transferase mu 5) (**Figure 6A**). Similarly, *Sult2a4* (sulfotransferase family 2A member 4) and *Sult2a7* (sulfotransferase family 2A member 7) were significantly upregulated. In contrast, *Ugt1a6b* (UDP-glucuronosyltransferase family 1 member A6b), involved in glucuronidation, and *Mat1a* (methionine adenosyltransferase 1A), which participates in the biosynthesis of S-adenosylmethionine as the methyl donor for methylation, were significantly downregulated. RT-qPCR (**Figure 6B**) confirmed the upregulation of *Gsta1*, *Gstm1*, and *Gstm3*, as well as the downregulation of *Ugt1a6b* in PFOS-exposed dams. Collectively, these findings demonstrated that maternal PFOS exposure differentially regulated hepatic phase II metabolism-related genes, predominantly characterized by increased expression of genes involved in glutathione conjugation and sulfation, whereas other phase II pathways were minimally impacted.

**Figure 6.**
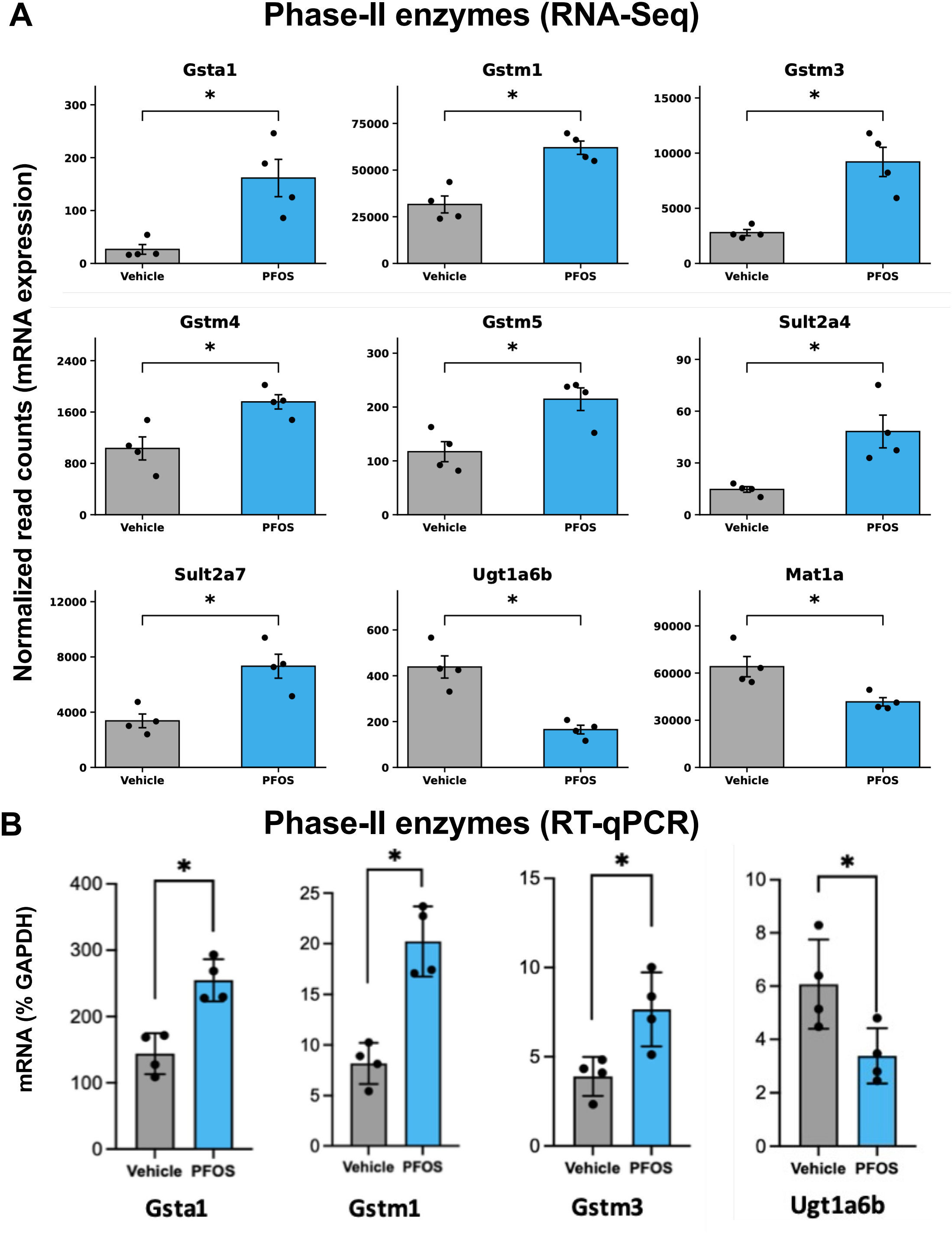
Maternal PFOS exposure differentially regulates hepatic phase-II drug-metabolizing enzymes. **A.** RNA-seq analysis of genes associated with hepatic phase II metabolism in vehicle- and PFOS-exposed dams. PFOS significantly increased the expression of glutathione *S*-transferase genes, including Gsta1, Gsta2, Gstm1, Gstm3, Gstm4, and Gstm5, as well as the sulfotransferase genes Sult2a4 and Sult2a7. In contrast, Ugt1a6b and Mat1a were significantly downregulated. **B.** RT-qPCR analysis of selected phase II enzyme genes to evaluate transcriptional changes following PFOS exposure. Gene expression was normalized to Gapdh. For RNA-seq, data are presented as mean ± SEM of normalized counts from four biological replicates per group, with individual data points shown. Asterisks indicate FDR-BH < 0.05. For RT-qPCR analyses, statistical significance was evaluated using two-tailed Student’s t-tests, with *p* < 0.05 considered significant.

#### Transporters

To investigate the effects of maternal PFOS exposure on hepatic transport functions, we examined the expression of genes encoding ATP-binding cassette (ABC) transporters, solute carrier (SLC) transporters, and ATP-dependent ion pumps (**Figure 7**). Maternal PFOS exposure broadly suppressed hepatic transporter gene expression. Among the 23 significantly differentially expressed transporter genes, 22 were downregulated, whereas only *Atp8b5* was upregulated in PFOS-exposed dams compared with vehicle controls. Notably, PFOS significantly decreased the expression of several ABC transporters associated with lipid handling and intracellular membrane homeostasis, including *Abca1*, *Abca5*, *Abca6*, and *Abca9*. Among these, ABCA1 is an important mediator of cellular cholesterol efflux and high-density lipoprotein (HDL) biogenesis, whereas ABCA5 participates in lysosomal cholesterol homeostasis. Additional downregulated ABC transporters included *Abca3*, which is involved in intracellular phospholipid transport and surfactant lipid packaging, and *Abcc9*, which encodes a regulatory subunit of ATP-sensitive potassium channels.

**Figure 7.**
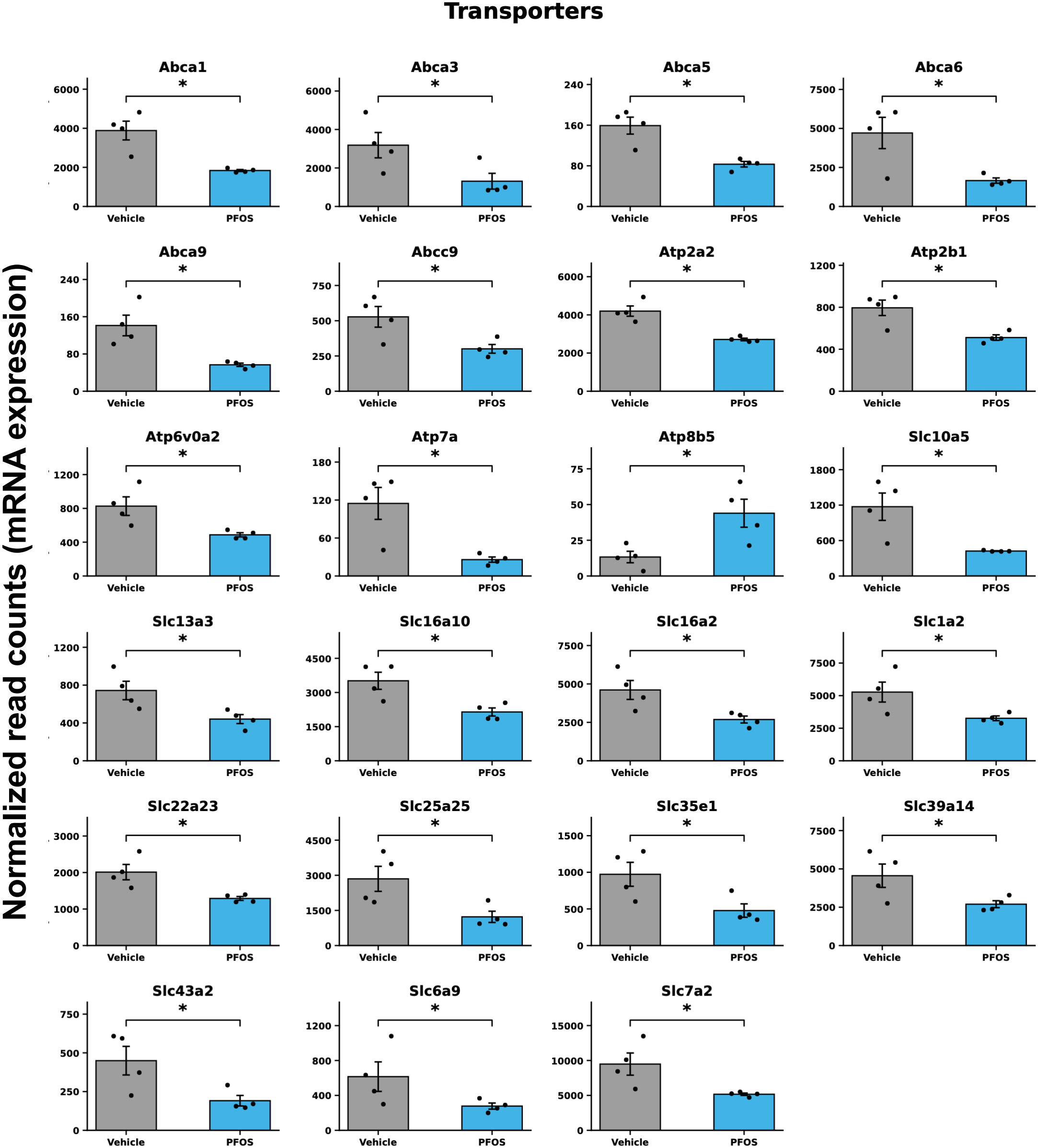
Maternal PFOS exposure broadly downregulates hepatic membrane transporter gene expression. RNA-seq analysis of 23 significantly differentially expressed genes encoding ATP-binding cassette (ABC) transporters, solute carrier (SLC) transporters, and ATP-dependent ion pumps in vehicle- and PFOS-exposed dams. PFOS significantly decreased the expression of multiple ABC transporters involved in lipid trafficking and membrane homeostasis, including Abca1, Abca3, Abca5, Abca6, Abca9, and Abcc9. Downregulated SLC transporters included genes associated with amino acid transport (Slc1a2, Slc6a9, Slc7a2, and Slc43a2), thyroid hormone transport (Slc16a2 and Slc16a10), divalent metal homeostasis (Slc39a14), mitochondrial nucleotide transport (Slc25a25), and bile acid transport (Slc10a5). PFOS also decreased expression of ATP-dependent transport proteins involved in calcium homeostasis (Atp2a2 and Atp2b1), copper transport (Atp7a), and organellar acidification (Atp6v0a2). In contrast, Atp8b5 was significantly upregulated. Data are presented as mean ± SEM of normalized RNA-seq counts from four biological replicates per group, with individual data points shown. Asterisks indicate FDR-BH < 0.05.

PFOS exposure also significantly reduced the expression of multiple SLC transporters involved in nutrient, metabolite, and ion homeostasis. These included amino acid transporters *Slc1a2* (glutamate), *Slc6a9* (glycine), *Slc7a2* (cationic amino acids), and *Slc43a2* (large neutral amino acids), as well as *Slc13a3*, which mediates sodium-dependent dicarboxylate transport. Furthermore, *Slc16a2* and *Slc16a10*, which participate in thyroid hormone transport, were significantly downregulated. PFOS also decreased *Slc39a14*, a transporter involved in cellular uptake and homeostasis of divalent metals, including zinc, manganese, and iron. Additional downregulation patterns were observed in *Slc25a25*, a mitochondrial ATP-Mg/phosphate carrier; *Slc35e1*, a relatively poorly characterized member of the SLC35 family; *Slc22a23* (organic ion transporter) and *Slc10a5* (bile acid transporter), and *Slc39a14* (transmembrane metal ion transporter that imports manganese, zinc, iron, and cadmium). Among ATP-dependent transport proteins, PFOS significantly decreased *Atp2a2* and *Atp2b1*, which encode calcium ATPases involved in intracellular calcium sequestration and extrusion, respectively, along with *Atp7a*, a copper-transporting ATPase, and *Atp6v0a2*, a component of the vacuolar proton pump involved in organellar acidification. In contrast, *Atp8b5*, a member of the P4-type ATPase family, was significantly upregulated. Collectively, these findings revealed widespread transcriptional downregulation of genes associated with hepatic lipid trafficking, nutrient and metabolite transport, metal and calcium homeostasis, and intracellular membrane functions following maternal PFOS exposure, suggesting predominantly suppressive transcriptional remodeling of hepatic transport-related pathways.

#### Maternal PFOS exposure suppressed distinct hepatic nuclear receptor gene expression

Given the important roles of nuclear receptors in regulating hepatic xenobiotic biotransformation and metabolic homeostasis, we next investigated whether maternal PFOS exposure altered hepatic nuclear receptor expression. Consistent with the transcriptional patterns observed in the heatmap (**Figure 4**), (RNA-seq) analysis revealed significant downregulation of all six nuclear receptor genes examined, including *Esr1* (estrogen receptor 1), *Nr2c2* (nuclear receptor subfamily 2 group C member 2, also known as testicular receptor 4), *Nr3c1* (nuclear receptor subfamily 3 group C member 1, encoding the glucocorticoid receptor), *Ppara* (peroxisome proliferator-activated receptor alpha), *Rora* (RAR-related orphan receptor alpha), and *Thrb* (thyroid hormone receptor beta) (**Figure 8A**). These nuclear receptors participate in diverse hepatic regulatory processes, including lipid metabolism, endocrine signaling, stress responses, and transcriptional regulation of metabolic pathways. RT-qPCR) (**Figure 8B**) confirmed the downregulation of *Ppara* mRNA expression in PFOS-exposed dams, whereas hPXR and hCAR expression remained unchanged. Collectively, these findings demonstrate that maternal PFOS exposure was associated with predominantly suppressive transcriptional remodeling of hepatic nuclear receptor signaling, particularly involving receptors implicated in lipid metabolism and metabolic regulation, without significant changes in PXR or CAR mRNA expression.

**Figure 8.**
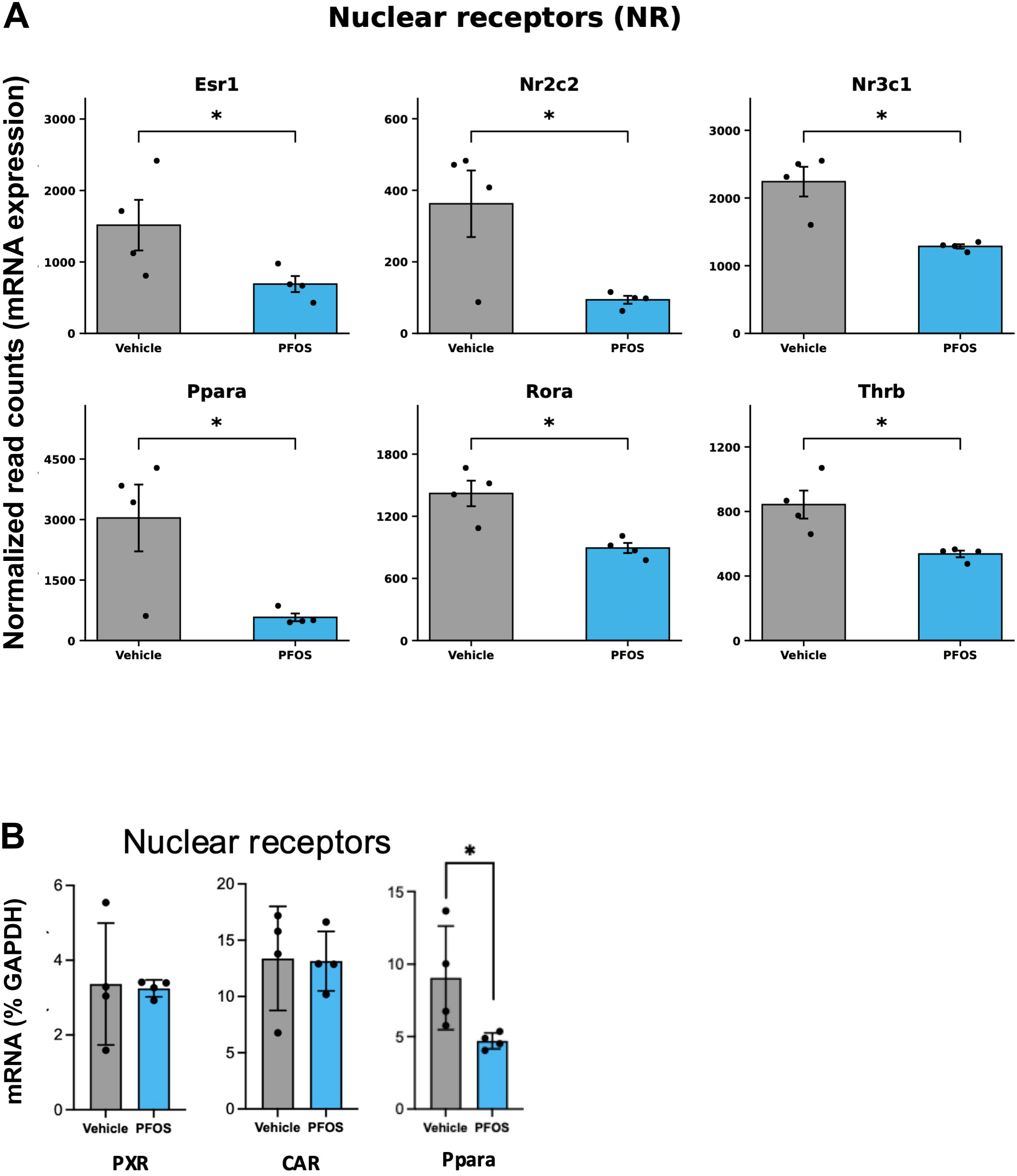
Maternal PFOS exposure downregulates hepatic nuclear receptors involved in metabolic and transcriptional regulation. RNA-seq analysis of six nuclear receptor genes in vehicle- and PFOS-exposed dams. PFOS significantly decreased the expression of Esr1 (estrogen receptor α), Thrb (thyroid hormone receptor β), Nr2c2 (testicular receptor 4), Ppara (peroxisome proliferator-activated receptor α), Rora (retinoic acid receptor-related orphan receptor α), and Nr3c1 (glucocorticoid receptor). These nuclear receptors participate in the transcriptional regulation of hepatic lipid and energy metabolism, hormonal signaling, and cellular homeostasis. Data are presented as mean ± SEM of normalized RNA-seq counts from four biological replicates per group, with individual data points shown. Asterisks indicate FDR-BH < 0.05. **B.** RT-qPCR analysis of selected NR genes to evaluate transcriptional changes following PFOS exposure. Gene expression was normalized to Gapdh. Statistical significance was evaluated using two-tailed Student’s t-tests, with *p* < 0.05 considered significant.

Beyond the alterations in hepatic xenobiotic metabolism, pathway enrichment analysis (**Figure 2**) revealed significant changes in pathways related to cell proliferation and stress response, vascular signaling and hepatic regeneration, cell adhesion and structural integrity, and tumor-suppressive regulation following PFOS exposure. We therefore further examined selected genes involved in these biological processes (**Figure 9**).

**Figure 9.**
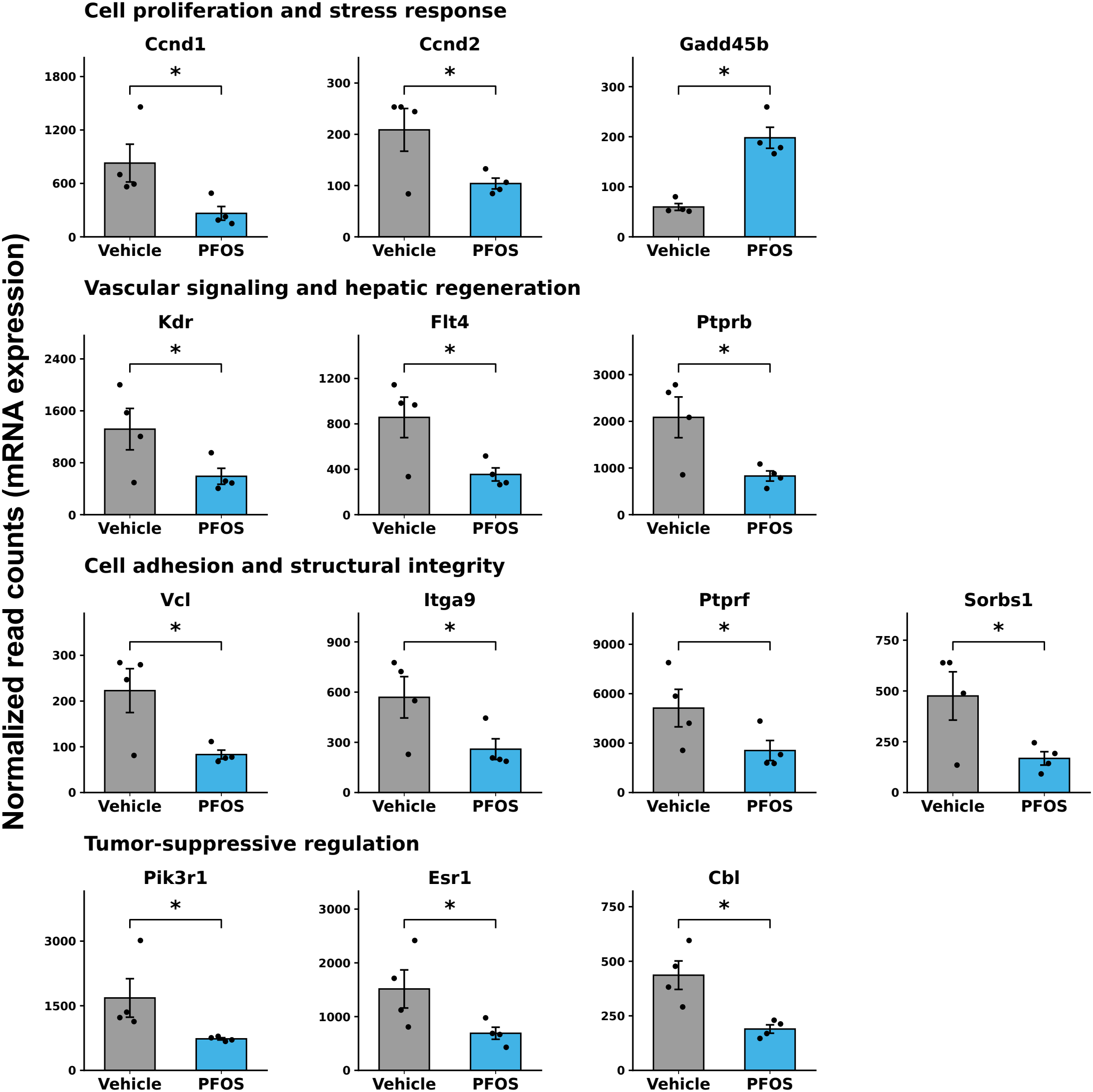
Maternal PFOS exposure alters hepatic transcriptional programs associated with cellular stress, proliferation, vascular signaling, and structural integrity. Cell proliferation and stress response: PFOS significantly decreased Ccnd1 and Ccnd2 expression while increasing Gadd45b expression, indicating altered transcriptional regulation of cell-cycle progression and stress responses. Vascular signaling and hepatic regeneration: PFOS significantly decreased Kdr, Flt4, and Ptprb expression, suggesting alterations in vascular and endothelial regulatory pathways. Cell adhesion and structural integrity: PFOS significantly downregulated Vcl, Itga9, Ptprf, and Sorbs1, genes associated with cell adhesion, cytoskeletal organization, and cell–matrix interactions. Tumor-suppressive regulation: PFOS significantly reduced the expression of Pik3r1, Esr1, and Cbl, which participate in cell growth regulation and intracellular signaling. Data are presented as mean ± SEM of normalized RNA-seq counts from four biological replicates per group, with individual data points displayed. Asterisks indicate FDR-BH < 0.05.

PFOS exposure significantly downregulated *Ccnd1* (cyclin D1) and *Ccnd2* (cyclin D2), which regulate cell-cycle progression, whereas *Gadd45b* (growth arrest and DNA damage-inducible beta), involved in cellular stress responses, was significantly upregulated. Genes associated with vascular signaling and endothelial homeostasis, including *Kdr* (kinase insert domain receptor), *Flt4* (Fms-related receptor tyrosine kinase 4), and *Ptprb* (protein tyrosine phosphatase receptor type B), were significantly downregulated. Similarly, genes involved in cell adhesion and cytoskeletal organization, including *Vcl* (vinculin), *Itga9* (integrin subunit alpha 9), *Ptprf* (protein tyrosine phosphatase receptor type F), and *Sorbs1* (sorbin and SH3 domain-containing protein 1), exhibited significantly reduced expression. Additionally, *Pik3r1* (phosphoinositide-3-kinase regulatory subunit 1), *Esr1* (estrogen receptor 1), and *Cbl* (Cbl proto-oncogene), which participate in growth-factor signaling and regulation of cellular proliferation, were significantly downregulated.

Collectively, these findings suggest that maternal PFOS exposure induces a predominantly suppressive transcriptional signature involving cell-cycle progression, vascular signaling, cell adhesion, and growth-regulatory pathways, accompanied by increased expression of the stress-responsive gene *Gadd45b*. This pattern suggests altered cellular stress adaptation and potentially compromised hepatic tissue maintenance, structural integrity, and regenerative capacity, although these functional consequences require further investigation.

## DISCUSSION

Taken together, our findings demonstrate that sustained PFOS exposure throughout pregnancy and lactation induced substantial alterations in maternal hepatic metabolic and transcriptional homeostasis in hPXR-hCAR-CYP3A4-CYP3A7 quadruple-humanized mice (**Figure 10**). At weaning (PND21), PFOS-exposed dams exhibited increased serum triglyceride levels and hepatocellular cytoplasmic vacuolation consistent with steatosis-like histopathological changes. Transcriptomic analyses revealed widespread dysregulation of hepatic pathways involved in lipid metabolism, xenobiotic biotransformation, membrane transport, and cellular stress responses. Specifically, PFOS increased the expression of the lipid-associated gene *Fabp1* while decreasing *Ppara* and *Cpt1a*, suggesting altered fatty acid handling and oxidative metabolism. Xenobiotic-processing pathways were also extensively remodeled, as evidenced by increased expression of human *CYP3A4*, *Cyp4a14*, and multiple glutathione *S*-transferases, alongside decreased *Ugt1a6b* expression. In contrast, numerous hepatic transporter genes were downregulated, indicating broad transcriptional changes in lipid trafficking, nutrient transport, and cellular ion homeostasis. Furthermore, increased *Gadd45b* expression accompanied by decreased *Ccnd1* and *Ccnd2* expression suggested altered cellular stress-response and growth-regulatory programs. Collectively, these findings indicate that maternal PFOS exposure perturbs hepatic lipid homeostasis and broadly remodels xenobiotic-processing and cellular regulatory pathways, highlighting the potential vulnerability of the maternal liver to environmental chemical exposure during pregnancy and lactation.

**Figure 10.**
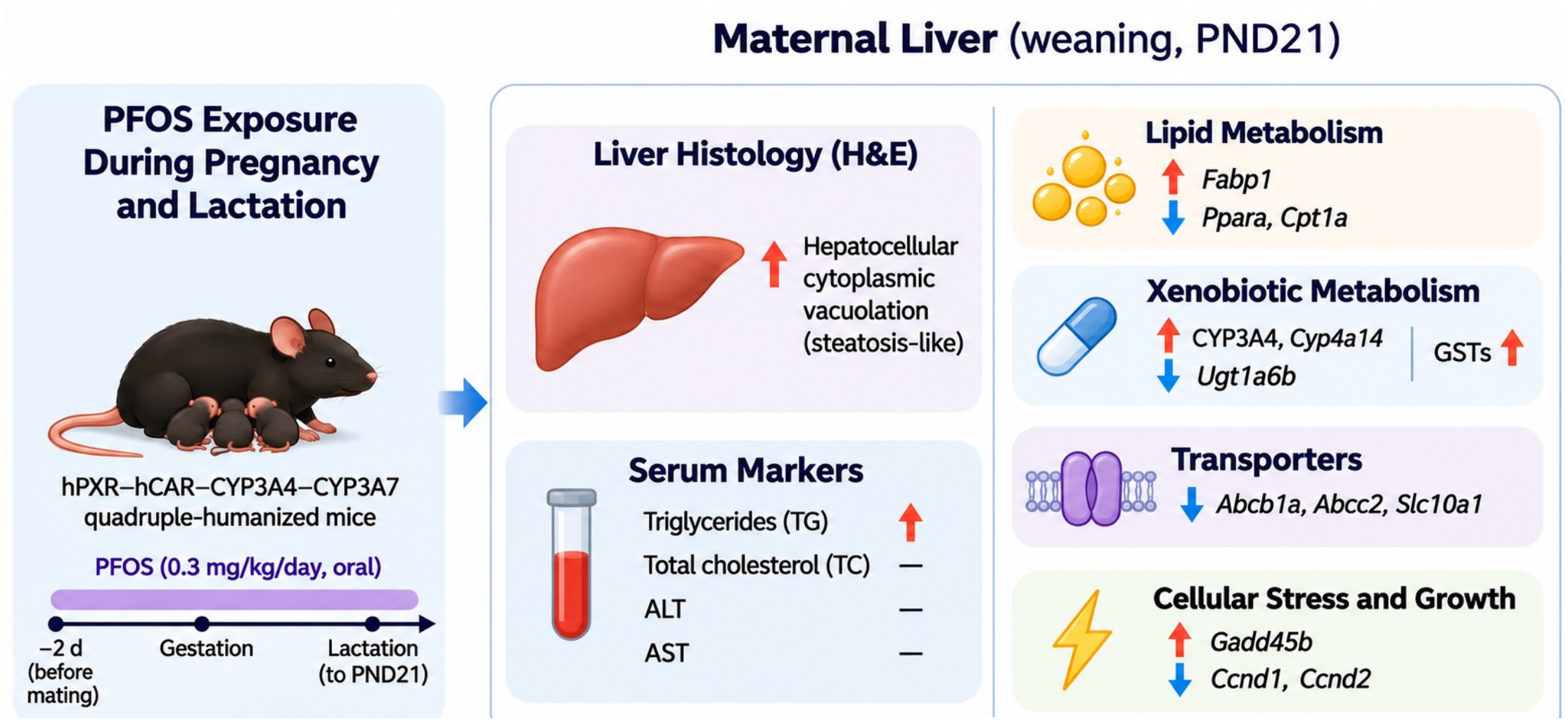
Proposed model summarizing PFOS-induced alterations in maternal hepatic lipid homeostasis, xenobiotic metabolism, and cellular stress responses. Schematic summary of the major hepatic effects of maternal PFOS exposure in hPXR-hCAR-CYP3A4-CYP3A7 quadruple-humanized mice. Following oral PFOS exposure from two days before mating through pregnancy and lactation until weaning (PND21), dams exhibited increased serum triglyceride levels and hepatocellular cytoplasmic vacuolation, without significant changes in total cholesterol, ALT, or AST. Hepatic transcriptional profiling revealed altered lipid-associated gene expression, including increased Fabp1 and decreased Ppara and Cpt1a, together with extensive changes in xenobiotic-processing genes. These include increased expression of human CYP3A4, Cyp4a14, and multiple glutathione *S*-transferases, decreased Ugt1a6b expression, and widespread downregulation of membrane transporter genes. PFOS additionally altered cellular stress and growth-regulatory pathways, characterized by increased Gadd45b and decreased Ccnd1 and Ccnd2 expression. Despite these changes, serum bile acid profiles were not significantly altered. Upward and downward arrows indicate increased and decreased values or gene expression, respectively, relative to vehicle controls. Collectively, these findings suggest that sustained maternal PFOS exposure perturbs hepatic lipid homeostasis and remodels xenobiotic-processing and cellular regulatory pathways during pregnancy and lactation.

The PFOS dose of 0.3 mg/kg body weight was selected based on previous experimental studies investigating metabolic effects following gestational and lactational exposure. Wan et al. (2014) administered PFOS at 0.3 and 3 mg/kg/day to pregnant CD-1 mice from gestational day 3 through postnatal day 21 and reported alterations in glucose homeostasis at the lower dose (Wan et al., 2014). Importantly, substantial interspecies differences in PFOS elimination kinetics exist, with serum elimination half-lives of approximately 1-2 months in rodents compared with several years in humans (Chang et al., 2012; Rosato et al., 2024). Thus, the selected dose provides an established experimental exposure level for investigating PFOS-induced maternal hepatic responses, although direct equivalence to typical human environmental exposure cannot be assumed without internal dosimetry or physiologically based pharmacokinetic modeling (Chou and Lin, 2021).

PFOS-induced hepatotoxicity has been linked to the modulation of multiple hepatic nuclear receptors, including PPARα, PXR, and CAR, which coordinately regulate xenobiotic biotransformation, lipid metabolism, and metabolic homeostasis. Early *in vitro* studies demonstrated that PFOS can activate both mouse and human PPARα, although species-dependent differences in receptor responsiveness have been reported (Shipley et al., 2004; Vanden Heuvel et al., 2006; Takacs and Abbott, 2007). Importantly, nuclear receptor knockout studies have demonstrated that PFAS-mediated hepatic transcriptional responses are not exclusively dependent on PPARα. Cheng and Klaassen (Cheng and Klaassen, 2008b) demonstrated that PFOA and PFDA induce hepatic cytochrome P450 enzymes through PPARα- and CAR-dependent mechanisms, providing mechanistic evidence for the involvement of multiple nuclear receptors in PFAS-mediated regulation of xenobiotic metabolism. Consistent with this concept, studies using PPARα-null mice demonstrated that PFOS retains the ability to alter hepatic gene expression in the absence of PPARα, with transcriptional signatures suggesting additional contributions from CAR and other nuclear receptors (Rosen et al., 2010). Furthermore, studies in primary human and rodent hepatocytes revealed overlapping but species-dependent transcriptional responses involving PPARα, PXR, and CAR signaling following PFOA and PFOS exposure (Bjork et al., 2011). *In vitro* reporter assays have also demonstrated PFOS-mediated activation of human PXR (Zhang et al., 2017), although another investigation reported no detectable activation of human PXR or CAR by PFOS under its experimental conditions (Behr et al., 2020b), indicating that receptor responsiveness may depend on experimental system, concentration, and cellular context. In the present study, maternal PFOS exposure in hPXR-hCAR-CYP3A4-CYP3A7 humanized mice markedly increased hepatic *CYP3A4* expression, consistent with enhanced human PXR-associated transcriptional signaling, especially considering that the mRNA of the prototypical target gene of CAR (Cyp2b10) was not altered. Concurrently, increased expression of the mouse PPARα-responsive genes in the *Cyp4a family*, despite decreased hepatic *Ppara* mRNA abundance, suggests enhanced downstream PPARα-associated metabolic signaling but not increased expression of the receptor itself. This apparent discrepancy is biologically plausible because nuclear receptor transcriptional activity is influenced by ligand availability, cofactor recruitment, and post-translational regulation and does not necessarily parallel receptor mRNA abundance. Supporting this interpretation, an *in vivo* study comparing wild-type, PPARα-null, and human PPARα-expressing mice demonstrated that PFOS induces hepatic transcriptional responses involving both PPARα-dependent and PPARα-independent mechanisms (Su et al., 2022). In addition to these nuclear receptor-associated responses, increased hepatic *Nqo1* expression in our study suggests engagement of the Nrf2-mediated antioxidant defense pathway in response to PFOS-induced cellular stress. This observation is consistent with previous *in vivo* findings demonstrating PFOS-mediated induction of *Nqo1* and other antioxidant response genes in mouse liver (Marques et al., 2020), although other studies have reported suppression of Nrf2 signaling following PFOS exposure, indicating context-dependent regulation of oxidative stress responses (Wan et al., 2016). Collectively, our findings suggest that maternal PFOS exposure induces coordinated changes in human PXR-associated xenobiotic metabolism, mouse PPARα-associated metabolic signaling, and Nrf2-related antioxidant defense during pregnancy and lactation, highlighting the complex interplay between xenobiotic sensing, lipid metabolism, and cellular stress responses during pregnancy and lactation.

Bile acids were quantified in the present study because they represent a major pathway for cholesterol metabolism and elimination. Interestingly, PFOS exposure did not alter serum bile acid concentrations and the composition also remained largely unchanged. Previous studies have demonstrated that PFAS can disrupt bile acid homeostasis, although the magnitude and direction of these effects vary considerably among individual PFAS compounds and experimental models. Perfluorodecanoic acid (PFDA), but not perfluorooctanoic acid (PFOA), significantly increased circulating bile acids in mice through mechanisms involving PPARα-dependent suppression of hepatic uptake transporters (Cheng and Klaassen, 2008a). Subsequent studies demonstrated that PFDA-induced increases in circulating bile acids were associated with upregulation of hepatic multidrug resistance-associated transporters Mrp3 (Abcc3) and Mrp4 (Abcc4), involving PPARα- and Nrf2-dependent regulation (Maher et al., 2008). Similarly, perfluorononanoic acid (PFNA) increased serum bile acid concentrations while decreasing hepatic bile acid synthesis and uptake transporter expression, predominantly through PPARα-dependent mechanisms but not CAR signaling (Zhang et al., 2018). More recently, studies showed that PFOA and PFDA differentially affect circulating bile acids despite both decreasing hepatic bile acid concentrations, further demonstrating that hepatic and systemic bile acid responses to PFAS exposure can be dissociated (Yu et al., 2024). Importantly, PFOS has also been shown to alter bile acid metabolism in human-derived hepatic systems. In HepaRG cells, PFOA and PFOS reduced the synthesis of several bile acid species (Behr et al., 2020a), whereas a study using liver-chimeric humanized mice reported elevated serum bile acids following PFOS exposure (Robarts et al., 2023). In contrast, our findings indicate that sustained PFOS exposure during pregnancy and lactation did not significantly alter circulating bile acid profiles in hPXR-hCAR-CYP3A4-CYP3A7 quadruple-humanized mouse dams. This discrepancy may reflect differences in PFAS chemistry, exposure dose and duration, species-specific nuclear receptor signaling, and the extensive physiological adaptations associated with pregnancy and lactation. Notably, although PFOS significantly decreased hepatic *Ppara* and *Slc10a5* expression in our study, these transcriptional changes were not accompanied by measurable alterations in serum bile acids. Because bile acid concentrations were assessed in serum but not in liver, bile, or intestinal contents, potential changes in hepatic bile acid pools, enterohepatic circulation, or transporter activity cannot be excluded. Collectively, these findings suggest that maternal PFOS exposure can induce extensive hepatic transcriptional remodeling without overt disruption of circulating bile acid homeostasis under the experimental conditions examined.

Our findings suggest that PFOS exposure may represent an environmental *first hit*, characterized by mild injury features including elevated circulating triglycerides, steatosis-like hepatocellular vacuolation, and transcriptional signatures of altered lipid metabolism, xenobiotic biotransformation, and cellular stress. Consistent with the multiple-hit hypothesis of MASLD pathogenesis (Tilg and Moschen, 2010; Buzzetti et al., 2016; Tilg et al., 2021), these initial alterations may increase hepatic susceptibility to additional metabolic insults, such as a Western diet, obesity, insulin resistance, or genetic predisposition, potentially accelerating liver disease progression. Although these interactions remain to be experimentally validated, our findings highlight the importance of considering environmental exposures alongside dietary and genetic risk factors in precision environmental health, calling for a more informed, individualized strategies for exposure prevention and metabolic liver disease risk reduction.

Several limitations of this study warrant consideration. First, although H&E staining revealed steatosis-like hepatocellular vacuolation, Oil Red O staining and direct quantification of hepatic triglycerides were not performed to confirm lipid accumulation. Second, transcriptomic findings were not systematically validated at the protein or functional levels, including nuclear receptor activation, drug-metabolizing enzyme activities, transporter functions, and insulin signaling. Third, bile acid profiling was limited to serum, precluding assessment of hepatic and intestinal bile acid pools. Finally, the single PFOS dose and endpoint assessment limit evaluation of dose-dependent and temporal responses. Future studies incorporating functional validation, multiple exposure levels, and additional metabolic challenges, such as a Western diet, are warranted to determine whether PFOS-induced hepatic alterations increase susceptibility to metabolic liver disease.

Despite these limitations, the present study provides important insights into the effects of sustained PFOS exposure on maternal hepatic homeostasis during pregnancy and lactation using a translationally relevant hPXR-hCAR-CYP3A4-CYP3A7 quadruple-humanized mouse model. Our findings demonstrate that PFOS exposure induces steatosis-like hepatic alterations, elevated circulating triglycerides, and extensive transcriptional remodeling of lipid metabolism, xenobiotic-processing, and cellular stress pathways, even in the absence of significant elevations in conventional liver injury biomarkers. These early alterations may represent an environmental *first hit* that predisposes the liver to additional metabolic insults, such as a Western diet or genetic susceptibility, although this possibility requires experimental validation. Collectively, this study highlights the importance of incorporating environmental exposures into assessments of metabolic liver disease susceptibility and provides a foundation for future investigations aimed at advancing precision environmental health and individualized disease prevention strategies.

## ACKNOWLEDGEMENTS

The authors would like to thank members of the Cui Laboratory for proof-reading the manuscript.

## FOOTNOTE

This work was supported by the National Institute of Environmental Health Sciences (NIEHS), National Institutes of Health (NIH), through grants R01ES031098, R01ES030197, P30ES030287, and T32ES015459 (Lim), National Institute of Diabetes and Digestive and Kidney Diseases (NIDDK) F31DK139707 (Lim), Environmental Health and Microbiome Research Center (EHMBRACE) at University of Washington, as well as startup funding (Cui) from the Department of Environmental and Molecular Toxicology, College of Agricultural Sciences, Oregon State University.

