## Supplemental Table 1 for "PFOS Exposure Across Pregnancy and Lactation Alters Hepatic Lipid Homeostasis, Drug Processing, and Cellular Stress Responses in hPXR-hCAR-CYP3A4-CYP3A7 Quadruple-Humanized Mouse Dams"

**Supplementary Table 1. The information for sequences of forward and reverse primers for RT-qPCR**

| gene | primer | |
| --- | --- | --- |
|  | forward | reverse |
| *CYP3A4* | GAGACTCTGGCTACTCATCC | CCTTCAGCAAGAGCTGGGGAC |
| *Cyp4a14* | CAGCTACCAAGGCAGTGTTCAG | GGACAAACGTCCATCAGAGGAC |
| *Cyp1a2* | CATCACAAGTGCCCTGTTCAAGC | AATGCTCCAGGTGATGGCTGTG |
| *Cyp2b10* | CAGACACCTCTGTGATGCCTTC | GCATCCTGATGAGGTAAGGGTC |
| *Nqo1* | TATCCTTCCGAGTCATCTCTAGCA | TCTGCAGCTTCCAGCTTCTTG |
| *Sult1a1* | TGAGACGCACTCACCCTGTTCT | TCCACAGTCTCCTCAGGTAGAG |
| *Sult1e1* | CTTCCAGGAGATGAAGAACAATCC | GGAAGTGGTTCTTCCAGTCTCC |
| *Sult5a1* | TCTTCGGCTCCTGGTTTGAC | TGGACAGCAGGCTGTAGTTG |
| *Ugt1a6b* | GCTGAGGCTTTGGGCAGAATTC | GTGATGAATGCCCGAGTCTTTGG |
| *Gstt1* | TATCCCGTTCCAGATGCACACG | CCAGGTAGAGCAAGATAGCCAC |
| *Gstk1* | ACCAGAGATGCTGGAGAAGGTG | GTGGACATTCCAGCCTTCACTG |
| *Gsta1* | CTGCCTTGGCAAAAGATAGGACC | CTTCCAGTAGGTGGATGTCCAC |
| *Gstm1* | TGTTTGAGCCCAAGTGCCTGGA | TAGGTGTTGCGATGTAGCGGCT |
| *Gstm3* | AGAGGAGGAGAGGATCCGTG | GGGACTGCAGCAGACTATCAT |
| *PXR* | GCA CCT GCT GCT AGG GAA TA | CTC CAT TGC CCC TCC TAA GT |
| *CAR* | GCAAACGGACAGATGGGAC | CTCAACTCCTCCCACATTCAG |
| *Ppara* | ACCTTGTGTATGGCCGAGAA | AAGGAGGACAGCATCGTGAA |
| *Slc22a21* | CGGCGTTATTCTATGGCTGGTTC | TGGAGTAGGCAGAGGTGATTCC |
| *Slc27a4* | GACTTCTCCAGCCGTTTCCACA | CAAAGGACAGGATGCGGCTATTG |
| *Gapdh* | GGCAAATTCAACGGCACAGT | GTCTCGCTCCTGGAAGATGG |

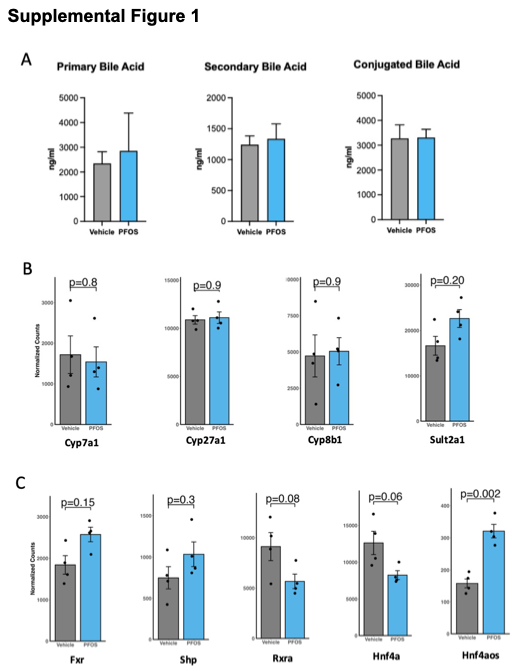

**Supplementary Figure 1. Maternal PFOS exposure does not significantly alter circulating bile acid profiles or hepatic expression of major bile acid regulatory genes.** **(A)** Serum concentrations of primary, secondary, and conjugated bile acids in vehicle- and PFOS-exposed hPXR-hCAR-CYP3A4-CYP3A7 quadruple-humanized mouse dams at weaning (PND21), quantified using LC-MS/MS. No significant differences were observed between treatment groups. **(B)** Hepatic mRNA expression of genes involved in bile acid synthesis and metabolism, including Cyp7a1, Cyp27a1, Cyp8b1, and Sult2a1. None of these genes exhibited statistically significant changes following PFOS exposure. **(C)** Hepatic expression of bile acid regulatory factors, including Fxr, Shp, Rxra, and Hnf4a, and the long noncoding RNA Hnf4aos. Although Fxr, Shp, Rxra, and Hnf4a were not significantly altered, Hnf4aos was significantly upregulated in PFOS-exposed dams (p = 0.002). Data are presented as mean ± SEM, with individual biological replicates shown where applicable. Statistical comparisons were performed between vehicle and PFOS groups, with p < 0.05 considered statistically significant. Gene expression values are presented as normalized RNA-seq counts.

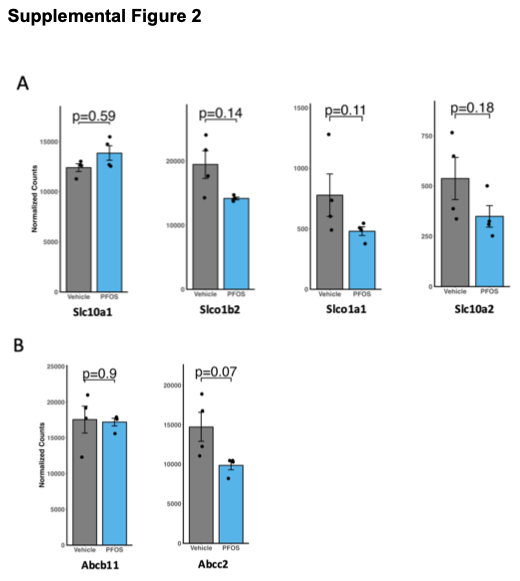

**Supplementary Figure 2. Maternal PFOS exposure does not significantly alter hepatic expression of major bile acid uptake and efflux transporters.** **(A)** Hepatic mRNA expression of bile acid uptake transporters, including Slc10a1 (Ntcp), Slco1b2 (Oatp1b2), Slco1a1 (Oatp1a1), and Slc10a2 (Asbt), in vehicle- and PFOS-exposed hPXR-hCAR-CYP3A4-CYP3A7 quadruple-humanized mouse dams. No statistically significant differences were observed between treatment groups. **(B)** Hepatic mRNA expression of bile acid efflux transporters Abcb11 (Bsep) and Abcc2 (Mrp2). Neither gene was significantly altered by PFOS exposure, although Abcc2 exhibited a decreasing trend (p = 0.07). Data are presented as mean ± SEM of normalized RNA-seq counts (n = 4 dams/group), with individual biological replicates shown. Statistical comparisons were performed using two-tailed Student's t-tests, with p < 0.05 considered statistically significant. These transcriptional findings complement the serum bile acid LC-MS/MS results presented in Supplementary Figure 1, supporting the absence of detectable changes in major bile acid homeostasis-related pathways under the experimental conditions.
